# A Dual-Reporter Nipah Virus Minigenome Platform for Antiviral Screening and Studies of Viral RNA Synthesis

**DOI:** 10.64898/2026.12.30.777557

**Authors:** Shuiyun Lan, Huanchun Zhang, Kaisi Xing, Charvi Magam, Niki H. Azadi, Yee Tsuey Ong, Raymond F. Schinazi, Uma S. Singh, Stefan G. Sarafianos

## Abstract

Nipah virus (NiV) is a highly pathogenic emerging virus for which effective antiviral therapeutics remain urgently needed. The requirement for biosafety level 4 containment restricts studies with infectious NiV and limits opportunities for antiviral drug discovery. Although several NiV minigenome systems have been developed, improved assay sensitivity, reproducibility, and compatibility with high-throughput screening (HTS) remain important objectives. Here, we describe the development and characterization of an optimized NiV Bangladesh-strain minigenome platform incorporating NanoLuc luciferase and mNeonGreen fluorescent reporters for complementary measurements of viral RNA synthesis. Systematic optimization of minigenome configuration, reporter arrangement, and viral replication protein expression reduced background reporter activity and increased the signal-to-background ratio to approximately 10⁴-fold in HEK293T cells. The platform was adapted to a 96-well screening format and demonstrated a Z′ factor of 0.6, supporting its suitability for antiviral compound evaluation. Using this platform, remdesivir (RDV) was found to inhibit minigenome activity with an EC_50_ of 0.16 μM, with concordant responses between the secreted NanoLuc and intracellular mNeonGreen readouts. Furthermore, the platform demonstrated sensitivity to type I interferons, supporting its utility for investigating host-mediated regulation of NiV RNA synthesis. Together, these findings establish a sensitive, dual-reporter NiV minigenome platform that enables quantitative evaluation of antiviral compounds and provides a complementary tool for mechanistic studies under reduced biocontainment conditions.

## Introduction

Nipah virus (NiV) is a highly pathogenic zoonotic agent that causes severe respiratory illness and encephalitis in humans. Since its identification in Malaysia in 1998, NiV has caused recurring outbreaks in South and Southeast Asia, particularly in Bangladesh and India. Case fatality rates range from 40% to 75%, depending on the outbreak and clinical setting [1–8]. Human-to-human transmission, the potential for severe disease, and the absence of widely available, approved antiviral therapeutics underscore the need for effective medical countermeasures. The World Health Organization (WHO) has designated NiV as a priority pathogen because of its epidemic potential and the substantial consequences of an uncontrolled outbreak [9, 10].

NiV belongs to the genus *Henipavirus* within the *Paramyxoviridae* family and is classified into two major genetic lineages: NiV Malaysia (NiV-MY) and NiV Bangladesh (NiV-BD). Infection studies have shown that NiV-BD is more pathogenic than NiV-MY [11]. NiV is an enveloped virus with a single-stranded, negative-sense RNA genome of approximately 18 kb [12–15]. The genome encodes six genes that produce nine proteins: nucleocapsid (N), phosphoprotein (P), matrix protein (M), fusion protein (F), glycoprotein (G), large viral RNA polymerase (L), and three accessory proteins (V, W, and C). The accessory proteins arise through alternative reading frames and RNA editing within the P gene. N, P, and L form the essential viral replication complex [12–14, 16–19]. The L protein contains the RNA-dependent RNA polymerase (RdRp) activity responsible for viral RNA synthesis, making the replication complex an attractive target for antiviral intervention [12–19]. The G and F proteins mediate viral attachment and fusion *via* the host receptors ephrin B2 and B3 [20]. Like other paramyxoviruses, NiV RNA genome obeys the “rule of six,” meaning its length must be divisible by six, which is required for proper encapsidation by the N protein and for efficient replication[21].

Despite considerable progress in NiV biology and pathogenesis therapeutic options remain limited [6] [22]. Ribavirin, a broad-spectrum nucleoside analog, has been used clinically, but its efficacy during the 2018 Kerala outbreak was inconclusive [22]. No other therapeutics have been used for treating NiV infection in patients, and only a few have been evaluated in animal models. In a lethal challenge African green monkey model for NiV-BD, remdesivir conferred 100% survival when administered daily beginning 24 hours after infection and continuing for 12 days. Favipiravir provided complete protection against lethal NiV-MY [23] in Syrian hamsters when administered immediately postinfection and continued daily for 14 days [24]. The most advanced monoclonal antibody candidate is the cross-reactive human monoclonal antibody (mAb) m102.4. This antibody has been affinity matured to effectively neutralize both NiV and Hendra virus (HeV) attachment glycoprotein G by blocking its interaction with the host cellular entry receptors Ephrin B2/B3 [25, 26]. Nevertheless, the identification and optimization of additional antiviral candidates, particularly small molecules targeting viral replication, remain important priorities. Achieving this objective requires robust experimental systems capable of supporting quantitative compound evaluation and mechanistic investigation.

A major obstacle to NiV antiviral discovery is the requirement for biosafety level 4 (BSL-4) containment when working with highly contagious virus. Access to such facilities is limited, restricting the number of laboratories capable of conducting antiviral screening and detailed investigations of viral replication. Unlike full reverse genetics systems that require BSL-4 biocontainment [27–31], NiV minigenome (MG) systems provide a useful complementary approach by reproducing selected aspects of viral RNA transcription and replication without generating infectious virus. These systems typically consist of a reporter-containing viral RNA template together with the viral proteins required for RNA synthesis. Reporter expression provides an indirect, quantitative measure of replication-complex activity, enabling investigation of viral RNA synthesis and its inhibition under reduced biocontainment conditions.

Several NiV minigenome systems have been developed using bacteriophage T7 RNA polymerase or cellular RNA polymerase I (Pol I) to generate reporter-containing viral RNA templates [15, 27–32]. These approaches have contributed substantially to understanding NiV replication and the functions of viral proteins. More recently, alternative minigenome configurations, reporter systems, and stable or transient expression platforms have been described to facilitate antiviral evaluation [33–37]. For example, Ke and colleagues developed transient and stable NiV minigenome systems and examined their responses to antiviral compounds and interferons [35]. Other studies have explored transcriptionally and replication-competent reporter systems and additional minigenome configurations [33, 37]. A recent preprint has also described optimized RNA polymerase II-driven NiV minigenomes incorporating luciferase or fluorescent reporters [38]. Collectively, these studies establish the utility of NiV minigenomes for investigating viral RNA synthesis and identifying potential antiviral agents.

Despite these advances, further improvements in assay performance and experimental versatility remain desirable. Background reporter expression unrelated to viral polymerase activity can reduce assay sensitivity and complicate interpretation, particularly when evaluating compounds with modest inhibitory effects. In addition, assay variability, dependence on individual-well transfection, and limited compatibility with scalable screening workflows can constrain throughput and reproducibility. Furthermore, dual-reporter designs that pair a sensitive secreted luminescent readout with an intracellular fluorescent readout enables complementary quantitative and cellular measurements of minigenome activity and may help identify reporter-specific assay interference. Accordingly, the development of sensitive, reproducible minigenome assays with low background activity, robust pharmacological responses, and compatibility with multi-well screening formats remains an important objective.

Here, we describe the development and characterization of an optimized NiV-BD minigenome platform incorporating secreted NanoLuc luciferase and mNeonGreen fluorescent reporters as complementary readouts of viral RNA synthesis. We systematically evaluated minigenome configurations and reporter arrangements to improve the discrimination between replication-dependent and background reporter activity. We further characterized the resulting system using quantitative reporter measurements and established its applicability to antiviral compound evaluation in a 96-well format. The optimized platform achieved an approximately 10⁴-fold signal-to-background ratio and demonstrated robust assay performance, including a Z′ factor of 0.6. Using remdesivir as pharmacological probe, we evaluated concentration-dependent inhibition of minigenome activity and compared the responses obtained using the two reporter systems. We additionally examined the sensitivity of minigenome activity to type I interferons. Together, these studies establish a quantitatively characterized, dual-reporter NiV minigenome platform for antiviral screening and provide a complementary experimental tool for investigating factors that influence viral RNA synthesis.

## Results

### Generation and validation of NiV minigenome system

The Pol I-driven system offers a clear advantage over classical T7-driven systems because of its well-defined transcription start and termination sites. In the Pol I system, transcription produces RNA molecules lacking additional nucleotides or modifications, such as poly A tails or cap structures, at either end. Consequently, there is no requirement to incorporate ribozyme sequences or employ run-off *in vitro* transcripts to generate functional minigenomes. When Pol I-driven minigenome plasmids are transfected into eukaryotic cells, the host cellular RNA polymerase I (Pol I) transcribes the plasmid DNA to generate minigenome RNA transcripts containing authentic viral genomic termini. This feature ensures the production of transcripts that closely mimic the natural viral RNA, thereby providing a more accurate representation of the viral replication process and facilitating further studies on NiV replication and inhibition. We synthesized the minigenome sequence flanked by Pol I promoter and Pol I terminator sequences. For convenient and sensitive detection, we first chose NanoLuc with secretion signal peptides as a reporter. The length of the minigenome sequence was adjusted to match the rule of 6 for paramyxoviruses. For protein-expression plasmids, we amplified the genes from RNA samples by RT-PCR and cloned them into the pcDNA5-FRT-TO (Puro) vector. We also generated P-protein constructs with C or C/V/W-deficient mutations using PCR-directed mutagenesis and synthesized fragments. We tested the minigenome in HEK293T cells and BHK-21 cells with an N:L:P ratio of 3:2:1 as reported previously [21, 32] and obtained reporter NanoLuc activity exceeding 10^5^ RLU (Fig. 1). Abrogation of C protein expression modestly increased reporter activity relative to wild-type (WT) P, whereas simultaneous ablation of C, V, and W expression did not further enhance activity under these conditions, despite previous reports that accessory proteins can modulate paramyxovirus minigenome replication [15]. However, background reporter activity in the absence of L polymerase exceeded 10⁴ RLU in HEK293T cells (Fig. 1B) and 10³ RLU in BHK-21 cells (Fig. 1C), resulting in a signal-to-background ratio below 100.

**Fig. 1.**
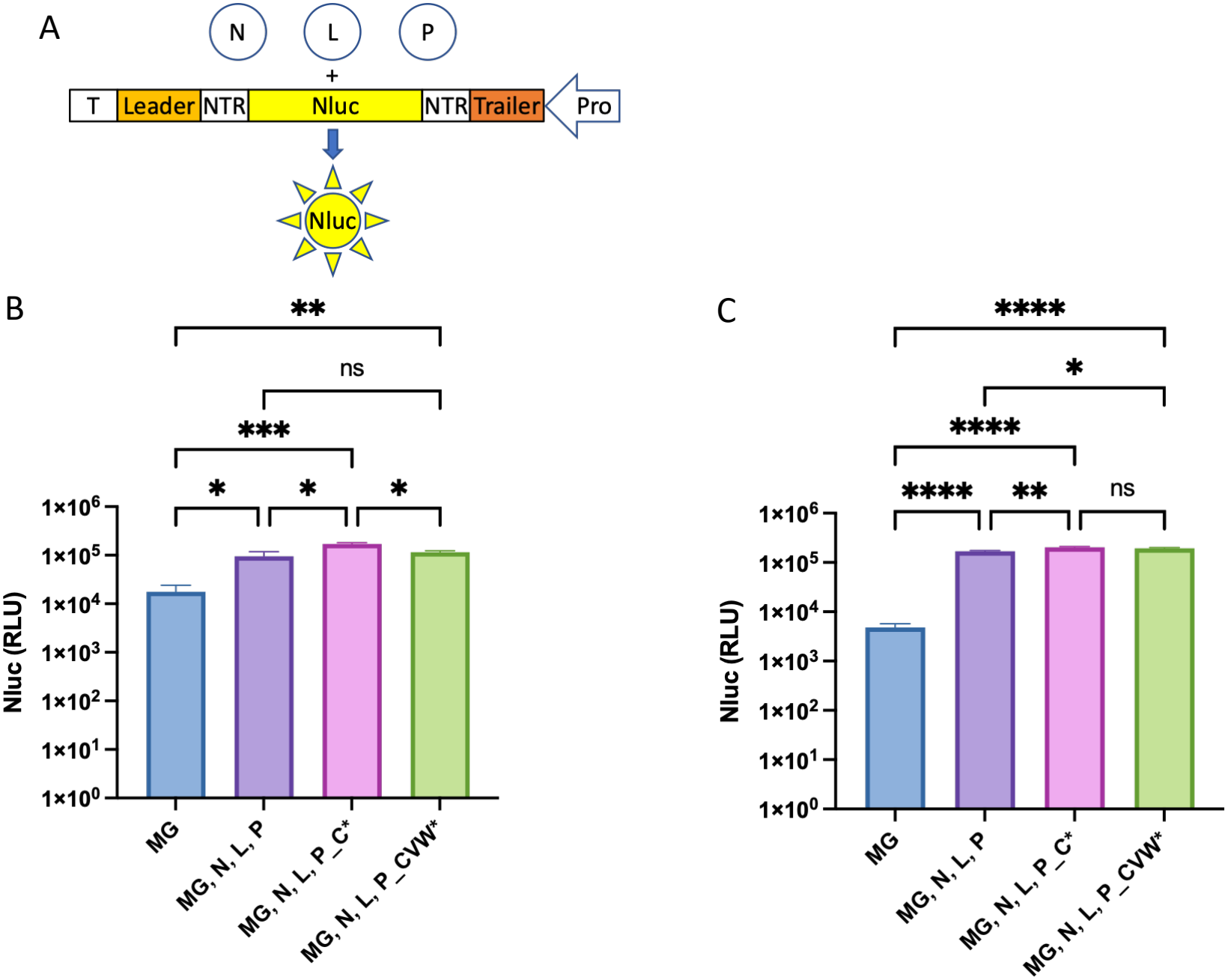
Generation and validation of NiV minigenome system. (A). Schematic diagram of NiV minigenome (MG) system. N: nucleocapsid, L: RNA-dependent RNA polymerase (RdRp), P: phosphoprotein. Nluc: NanoLuc; Pro: Pol I promoter; T: Pol I terminator; NTR: non-translated region; Leader: genome 3ʹ leader sequence; Trailer: genome 5ʹ trailer sequence. (B-C). NiV minigenome tested in HEK293T cells (B) and BHK-21 cells (C). Cells seeded in a 24-well plate were transfected with the indicated plasmids and jetPrime transfection reagent at the following amounts: MG 0.25 μg, N 0.15 μg, L 0.1 μg, P 0.05 μg. Data represent mean ± SD (n = 3); statistical significance was determined by one-way ANOVA with Dunnett’s post hoc test (* p < 0.05, ** p < 0.01, *** p < 0.001, **** p < 0.0001).

### Comparison of NiV minigenomes with different elements

To address the high background noise observed in the Pol I promoter-driven minigenome, we tested several modifications involving different elements. These included variations in reporter combination, minigenome orientation, inclusion of the CMV promoter, and addition of the HDV ribozyme (HDR) before the BGH terminator (Table 1). Constructs #612, #623, and #632 incorporated both NanoLuc and green fluorescent protein (eGFP or mNeonGreen) as complementary reporters. To enable complementary monitoring of viral RNA synthesis, we positioned mNeonGreen upstream of secreted NanoLuc separated by a self-cleaving P2A peptide linker. A summary of minigenome constructs and activities is listed in Table 1.

**Table 1.**
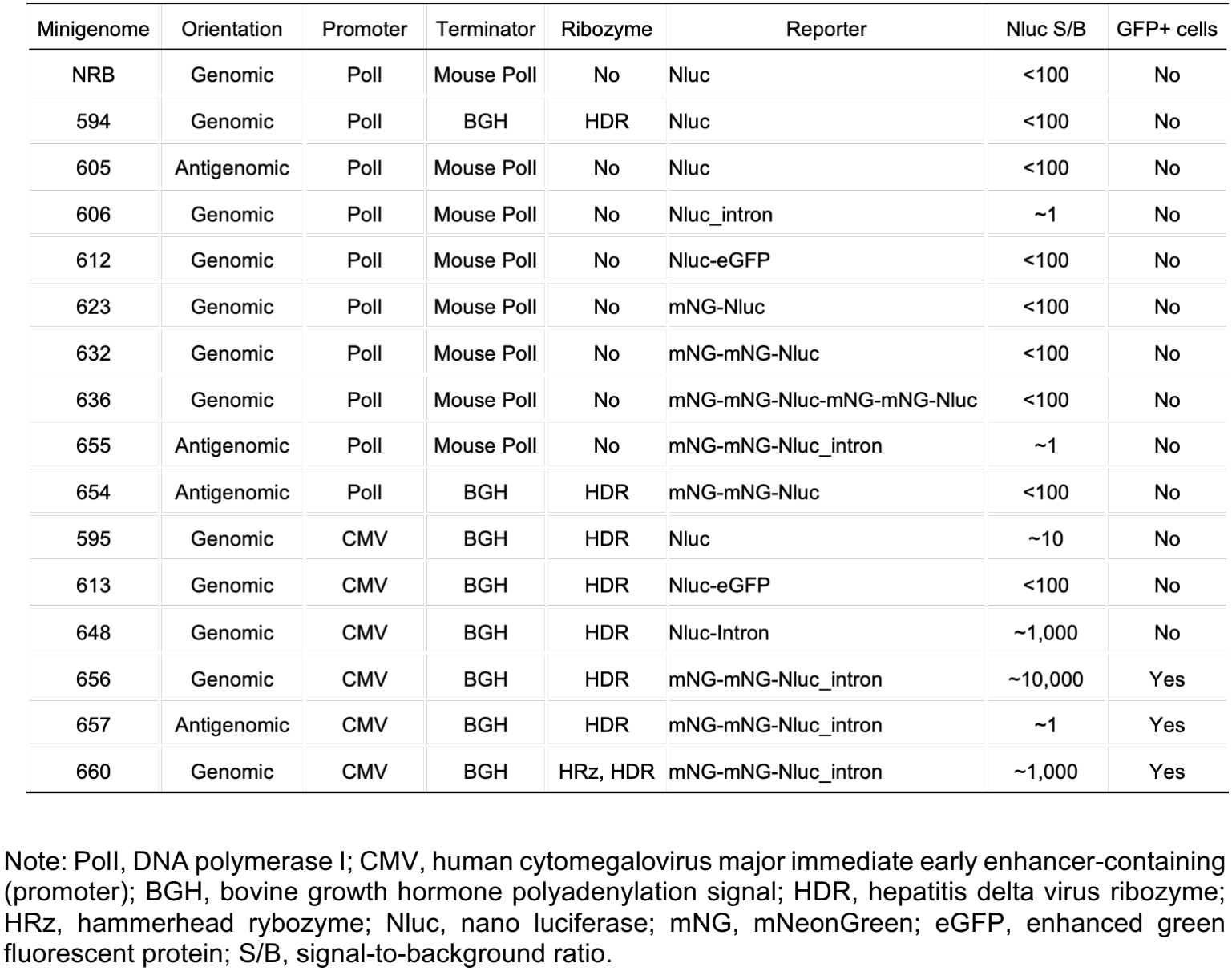
Summary of NiV minigenome constructs.

Among these constructs, #623 and #632 exhibited higher NanoLuc activity and an improved signal-to-background ratio, whereas neither #612, #623, nor #632—nor #636, which carried tandem reporter copies—produced detectable fluorescence prior to background optimization. The antigenomic-sense minigenome (#605) did not improve reporter activity or signal-to-background discrimination relative to the genomic-sense construct. Constructs #594 and #654, which utilized the Pol I promoter and HDR-BGH terminator, exhibited higher NanoLuc readings but did not enhance the signal-to-noise ratio because of persistently high background noise. Minigenomes incorporating the CMV promoter (#595 and #613) also exhibited high background noise. Incorporation of a *β*-globin intron into the NanoLuc coding sequence (constructs #648 and #656) substantially reduced replication-independent background reporter activity, increasing the signal to background ratio to approximately 1,000-fold (Fig. 2A, 2B, and Table 1). This improvement is consistent with reduced expression of functional reporter from nonreplicating templates [39–45], although the underlying mechanism was not directly investigated.

**Fig. 2.**
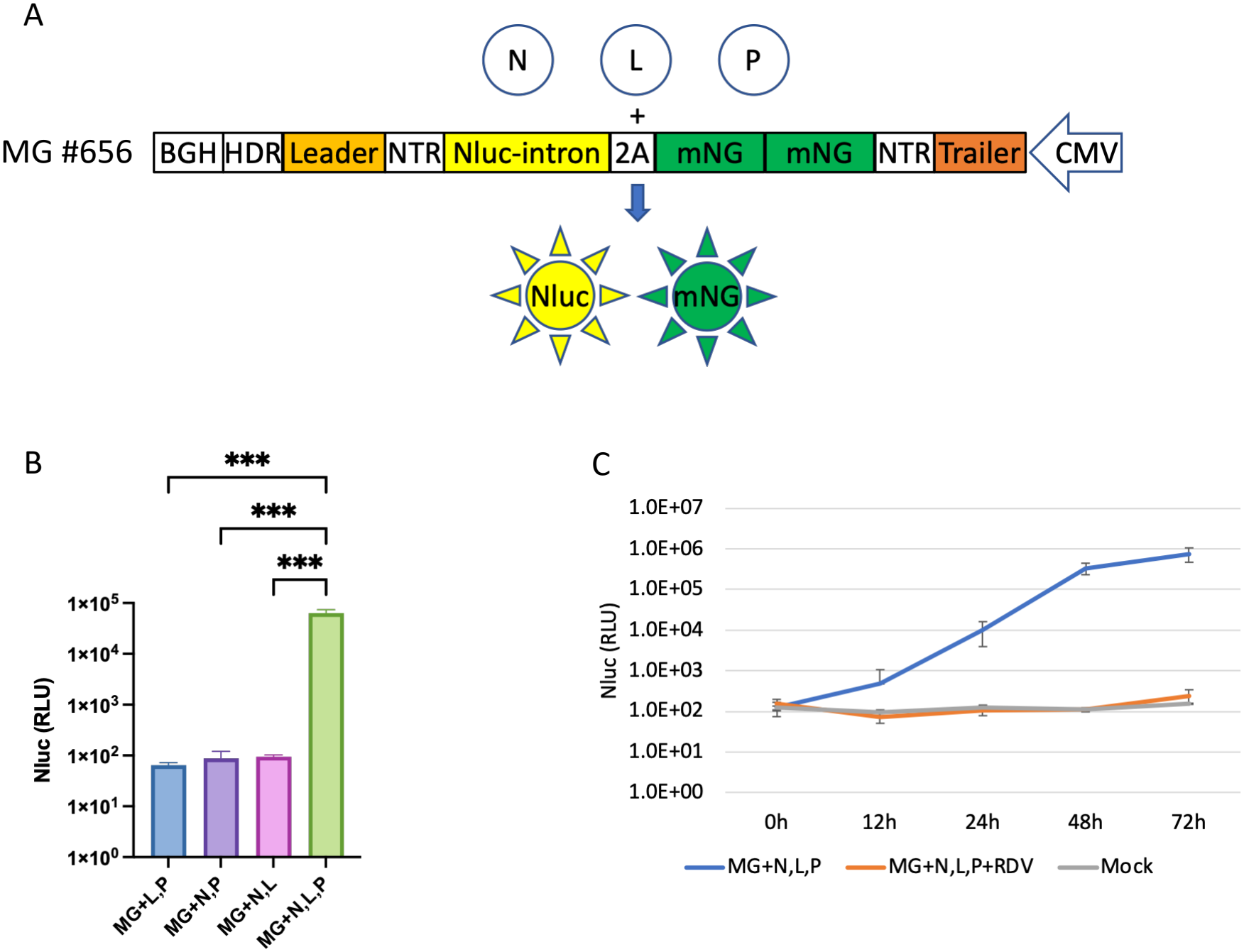
NiV minigenome optimization. (A) Schematic diagram of MG #656. N: nucleocapsid, L: RNA-dependent RNA polymerase (RdRp), P: phosphoprotein. Nluc: NanoLuc; mNG: mNeoGreen; CMV: CMV promoter; BGH: bovine growth hormone polyadenylation signal; HDR, hepatitis delta virus (HDV) ribozyme; NTR: non-translated region; Leader: genome 3ʹ leader sequence; Trailer: genome 5ʹ trailer sequence. (B) NiV minigenome replication requires all four essential components: MG, N, L, and P. 293T cells in 24-well plates were transfected with the indicated plasmids. NanoLuc was measured 48h post-transfection. (C) Time course of NiV minigenome replication. 293T cells in 24-well plates were transfected with the indicated plasmids. RDV (10 µM) was added 1h before transfection. Data represent mean ± SD (n = 3); statistical significance was determined by one-way ANOVA with Dunnett’s post hoc test (*** p < 0.001).

Time-course experiments showed that Nipah minigenome replication increased exponentially from 12h to 48h post-transfection and reached a plateau after 48h (Fig. 2C). Because 293T cells were over-confluent at 72h post transfection, we chose 48h post transfection as the assay endpoint. The minigenome replication activity was also sensitive to remdesivir (RDV), a broad-spectrum nucleoside analog inhibitor that interferes with the action of the viral RdRp and functions as a delayed chain terminator[46], indicating that minigenome replication was carried out by the viral polymerase.

### Role of the support-plasmid N:L:P ratios on minigenome rescue efficiency

The ratio of N:L:P may critically affect minigenome activity. Freiberg *et al.* showed that 3:2:1 plasmid ratio of N:L:P exhibited the greatest minigenome activity [32]. In our validation experiments, however, combination with more L plasmid produced higher activity. We therefore tuned the plasmid ratios for minigenome #656 in a 24-well format. Increasing the amount of N or L resulted in higher minigenome activity as measured by NanoLuc. Because the total amount of transfected plasmids cannot be increased indefinitely, we reduced the P plasmid amount. N:L:P ratios of 1:3:1/4 and 1:3:1/8 produced comparable maximum minigenome activity (Fig. 3A), increasing the signal-to-noise ratio to approximately 10,000. Further reducing the amount of P plasmid (1:3:1/16 and 1:3:1/32) decreased minigenome activity (Fig. 3B). Among the ratios tested, N:L:P ratio of 1:3:1/4 and 1:3:1/8, 1:3:1/5 produced the highest activity (Fig. 3C).

**Fig. 3.**
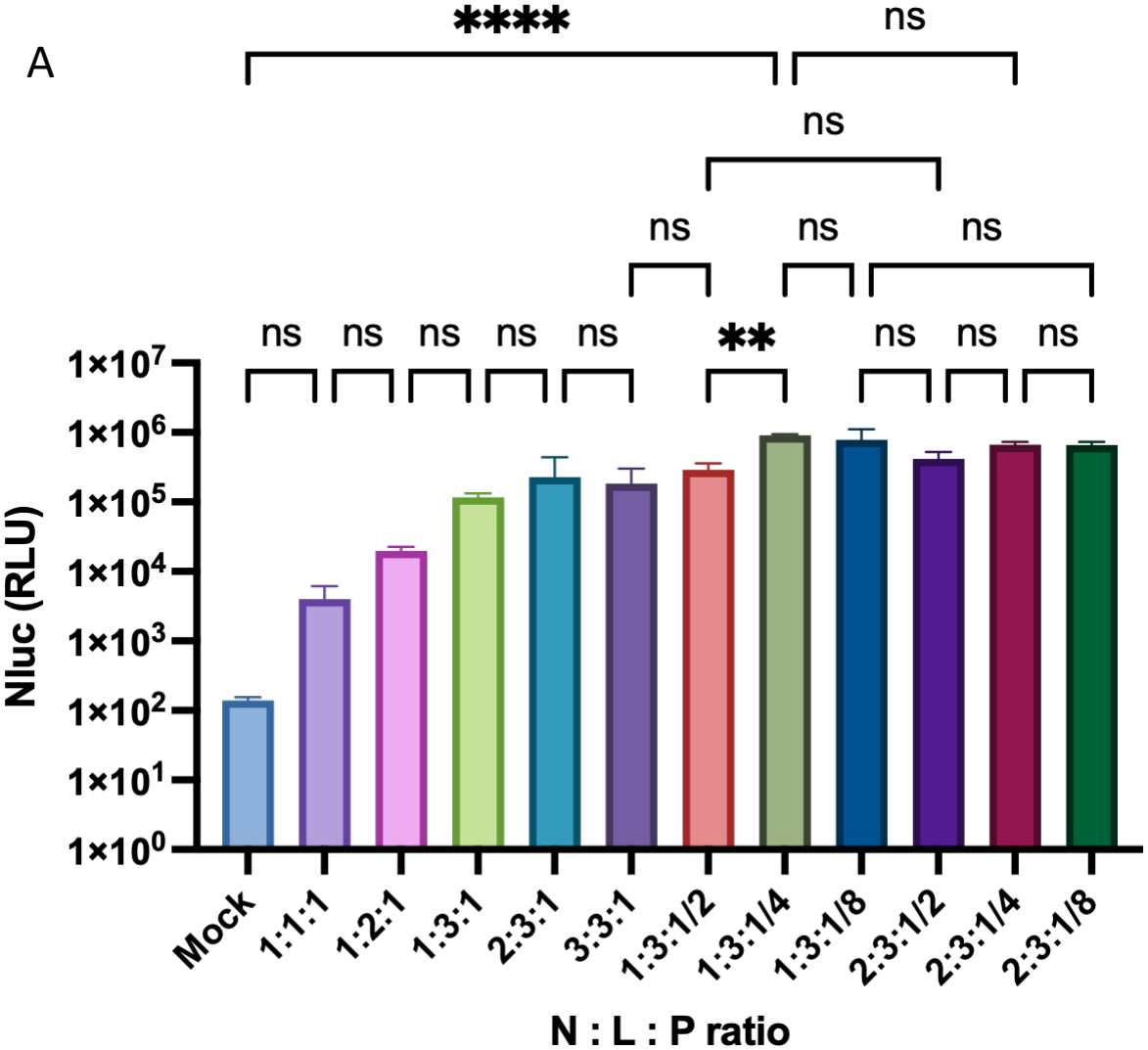
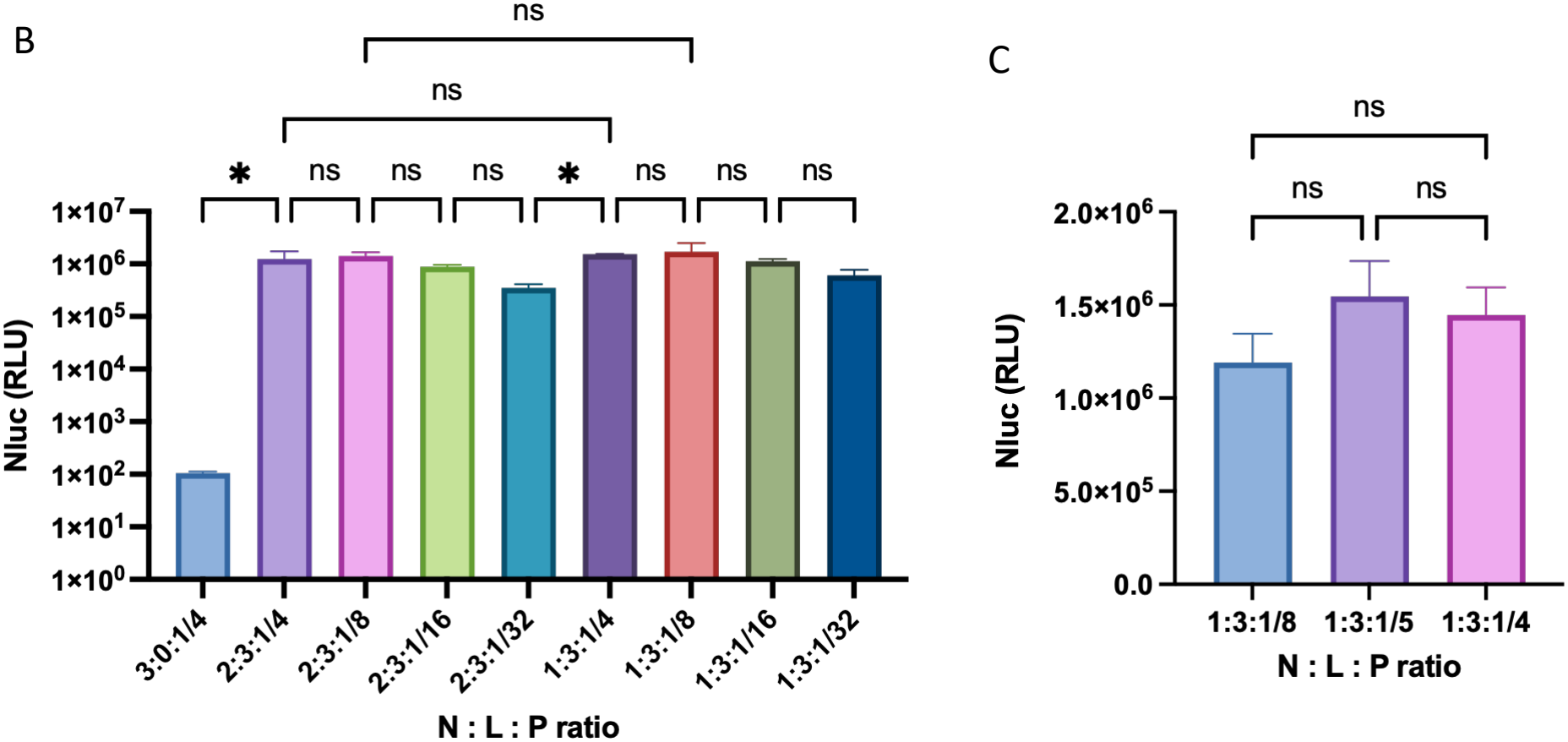
Optimization of NiV minigenome(MG) activity by varying the plasmid N:L:P ratios. 293T cells in 24-well plates were transfected with the indicated plasmids and ratio with jetPRIME transfection reagent. NanoLuc was measured 48h post-transfection. Data represent mean ± SD (n = 3); statistical significance was determined by one-way ANOVA with Dunnett’s post hoc test (* p < 0.05, ** p < 0.01, **** p < 0.0001).

### Establishment of a high-throughput screening (HTS) assay for potential antiviral compounds

Given the high signal-to-noise ratio of the minigenome system, HTS efforts become feasible through large-scale transfection of the minigenome, followed by reseeding and incubation of the transfected cells with test compounds. We transfected 293T cells with NiV-MG and N, L, and P plasmids in a 6-well or larger format. On the second day, cells were seeded into 96-well plates and incubated with serially diluted RDV. The EC_50_ values for inhibition of NiV minigenome activity, determined from secreted NanoLuc measurements, were 0.16 µM for RDV (Fig. 4), whereas 50% cytotoxic concentrations (CC_50_) measured by XTT assay were 16 µM for RDV (selectivity indices of 100). Importantly, RDV-induced reductions in mNeonGreen fluorescence closely paralleled NanoLuc inhibition (94.4% *vs.* 95.3% at 1 µM). This correlation further validates the complementary reporters within the Nipah minigenome system.

**Fig 4.**
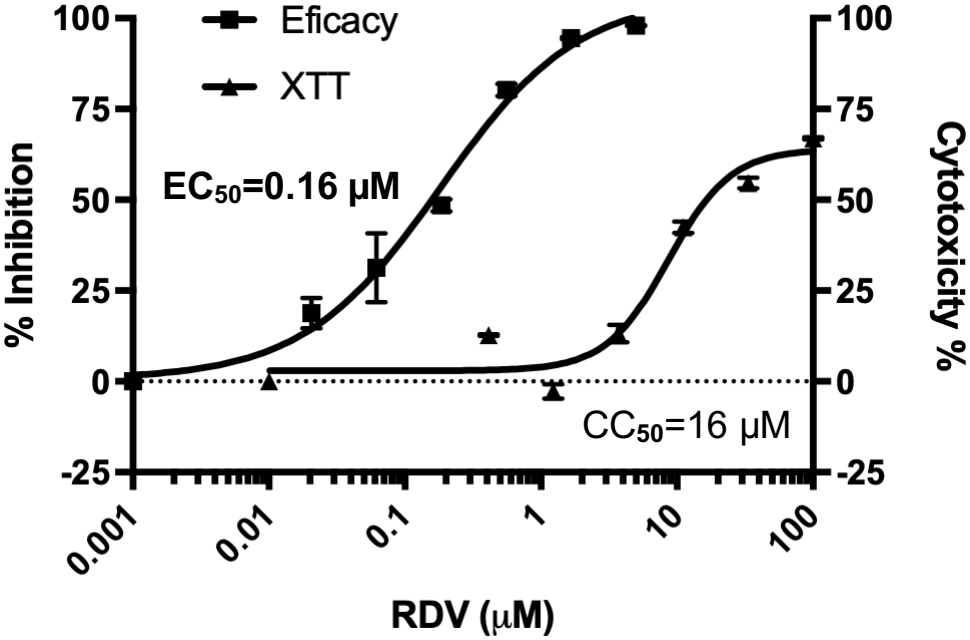
Concentration-dependent inhibition of NiV minigenome (MG) activity in 96-well format. HEK293T cells, transfected with minigenome #656 and N, L, P support plasmids were reseeded into 96-well plates and treated with serial dilutions of RDV (EC_50_=0.16 µM, CC_50_=16 µM). Secreted NanoLuc activity and cell viability (XTT) were measured 48 h post-treatment. Data represent mean ± SD from 3 independent experiments.

### Nipah minigenome (NiV-MG) activity is sensitive to IFN-α and IFN-β

Nipah virus V and W proteins exhibit interferon (IFN) antagonist activity by blocking signaling from the IFN-α/β receptor [47, 48]. To validate and measure the interferon response using our assay, we treated NiV-MG-transfected cells with IFN-α or IFN-β for 48 hours. Treatment with 0.2 nM IFN-α or IFN-β reduced minigenome reporter activity by 2-3 log_10_ in HeLa and Huh-7 cells (to near-background levels) and by ∼1 log_10_ in HEK293T cells (Fig. 5A). Conversely, 293T cells treated with Janus Kinase 1 and 2 (JAK1/2) inhibitors, ruxolitinib and baricitinib [49], exhibited increased minigenome replication (Fig. 5B). These findings demonstrate the sensitivity of Nipah minigenome replication to IFN-α and IFN-β and suggest that our system accurately mimics aspects of NiV replication, providing a robust platform for identification and evaluation of potential therapeutics.

**Fig. 5.**
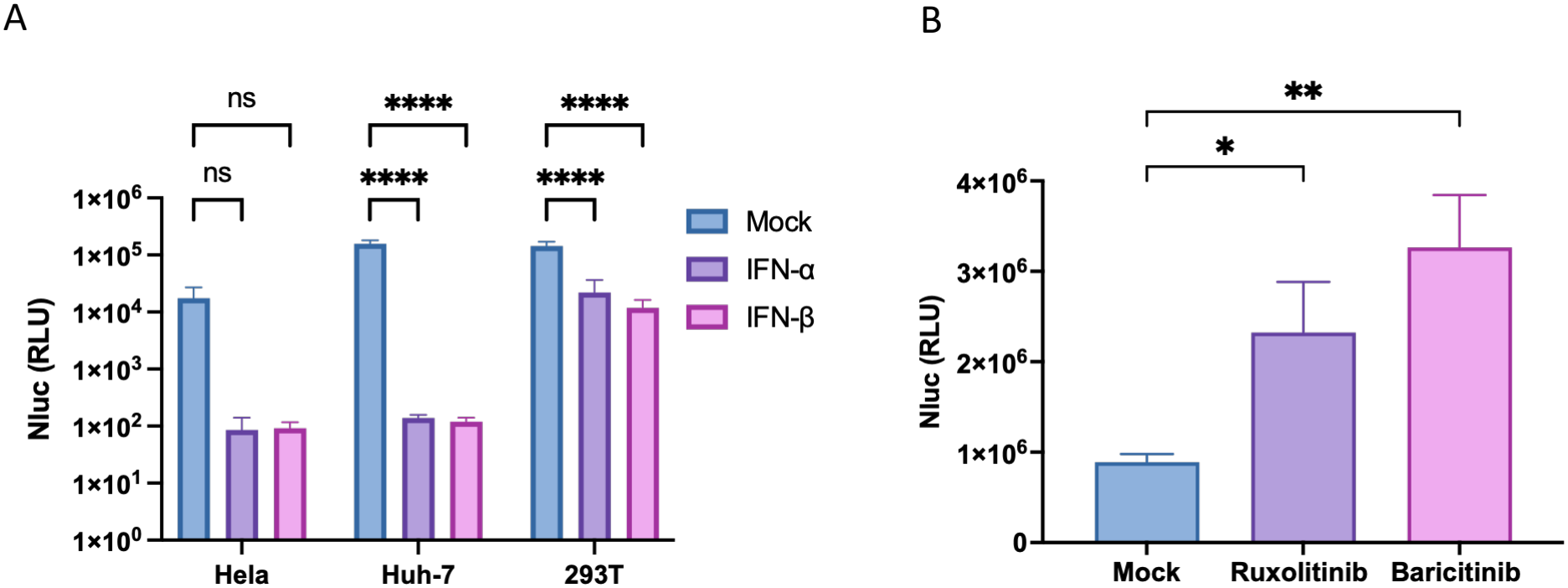
Sensitivity of NiV-MG activity to type I interferons and JAK1/2 inhibition. Cells were transfected with minigenome #656 and N, L, and P plasmids, and secreted NanoLuc activity was measured 48 h post-transfection. (A) HeLa, Huh-7, and HEK293T cells treated with 0.2 nM IFN-α or IFN-β at 1 h post-transfection. (B) HEK293T cells treated with 20 μM ruxolitinib or baricitinib at 1 h post-transfection. Data represent mean ± SD (n = 3); statistical significance was determined by one-way ANOVA with Dunnett’s post hoc test (* p < 0.05, ** p < 0.01, **** p < 0.0001).

## Discussion

Nipah virus (NiV) continues to pose a significant public health threat due to its high pathogenicity, potential for human-to-human transmission, and the limited availability of effective antiviral therapies. The requirement for biosafety level 4 (BSL-4) containment when working with infectious NiV presents a substantial obstacle to the systematic identification and characterization of new antiviral compounds. Minigenome (MG) systems provide a valuable complementary approach by enabling investigations of viral RNA synthesis without the production of infectious virus. However, their utility for antiviral discovery depends critically on assay sensitivity, reproducibility, and the ability to distinguish inhibition of viral replication-complex activity from nonspecific effects on reporter expression [15, 21, 29, 31, 32].

In the present study, we developed and characterized an optimized NiV-BD (Bangladesh-strain) minigenome platform incorporating NanoLuc luciferase and mNeonGreen fluorescent reporters. The resulting system demonstrated high signal-to-background discrimination, compatibility with a 96-well screening format, and concentration-dependent responses to RDV, an established inhibitor of viral RNA synthesis. These findings support its utility as a quantitative platform for evaluating novel/new antiviral compounds and conducting complementary mechanistic investigations.

Other studies have established the feasibility of NiV minigenome (NiV-MB) systems using different transcriptional approaches, reporter configurations, and expression platforms. Early strategies relied on T7 RNA polymerase or cellular RNA pol I and provided useful tools for investigating the functions of the viral replication machinery. More recently, transient and stable minigenome systems have been developed, including studies demonstrating sensitivity to selected nucleoside analogs and interferons. Optimized RNA pol II-driven minigenome systems incorporating luminescent or fluorescent reporters have also been reported. The key contribution of the present work is not the introduction of minigenome (MG) technology itself, but the systematic characterization of an assay configuration designed to improve quantitative performance and support pharmacological applications. A distinguishing feature of our platform is the incorporation of an intron-based strategy to suppress replication-independent reporter expression, thereby improving the discrimination between background activity and viral polymerase-dependent RNA synthesis. Combined with complementary luminescent and fluorescent readouts, this approach provides a sensitive and versatile system for quantitative pharmacological evaluation.

An important feature of the optimized system was the substantial improvement in signal-to-background discrimination achieved through systematic evaluation of minigenome configurations and expression conditions. Reporter activity in minigenome assays may arise from both viral polymerase-dependent RNA synthesis and background expression associated with the experimental configuration. Such background activity can limit assay sensitivity, particularly when evaluating chemical entities/ inhibitors that produce partial inhibition. The optimized system achieved an approximately 10^4^-fold signal-to-background ratio in HEK293T cells, providing substantial separation between replication-dependent and background reporter activity. This broad dynamic range facilitates the detection of changes in replication-complex activity and may improve the reliability of concentration-response measurements. Importantly, however, signal-to-background discrimination alone does not establish screening robustness, which also depends on well-to-well variability, reproducibility across experiments, and the stability of assay performance under screening conditions. Accordingly, the quantitative performance of the system was further evaluated in a multi-well format.

The optimized minigenome system demonstrated compatibility with a 96-well assay format and yielded a Z′ factor of 0.6. Because the Z′ factor incorporates both signal separation and variability, this result provides evidence that the assay can distinguish experimental conditions with sufficient precision for compound evaluation. Although this value supports the feasibility of screening applications, additional characterization would be required before extending the platform to large-scale or automated HTS. Such characterization could include assessments of interplate variability, assay stability, reproducibility across independent experiments, and the effects of compound-library components on reporter measurements. Nevertheless, the observed assay performance represents an important step toward adapting the system for systematic evaluation of inhibitors targeting NiV RNA synthesis.

A further advantage of the platform is the incorporation of complementary luminescent and fluorescent reporter measurements. Reporter-based antiviral assays can be affected by compounds that alter reporter activity, protein stability, cellular metabolism, or other processes unrelated to viral RNA synthesis. Consequently, inhibition of a single reporter signal does not necessarily establish a specific effect on the viral replication machinery. The availability of NanoLuc and mNeonGreen readouts provides an opportunity to evaluate whether inhibitory responses are consistent across distinct detection modalities. In the present study, the two reporter systems yielded concordant responses to the antiviral compounds examined, supporting the interpretation that the observed inhibition was not restricted to a single reporter measurement. Nevertheless, concordance between reporters does not exclude effects on shared cellular processes or components of the minigenome system. Complementary measurements of viral RNA abundance, together with appropriate assessments of cellular viability, would provide additional evidence for replication-specific inhibition.

To evaluate the pharmacological utility of the optimized platform, we examined the effects of RDV on minigenome activity. RDV produced concentration-dependent inhibition, with an apparent EC_50_ value of approximately 0.16 μM for RDV. These findings demonstrate that the assay can generate quantitative concentration-response relationships. The observed activity of RDV is consistent with its established inhibitory effects on viral RNA synthesis and its previously reported efficacy in experimental NiV infection models.

Because the NiV RdRp is a conserved, high-value therapeutic target, evaluating compounds from chemical libraries is particularly relevant. Our minigenome platform enables preliminary pharmacological profiling to prioritize candidates, compare structurally related analogs, and assess structure-activity relationships (SAR). However, apparent EC_50_ values from minigenome assays do not directly measure potency against infectious virus, as intracellular drug metabolism, replication kinetics, cellular context, and assay duration can alter efficacy in authentic infection, and the system does not capture the entire viral life cycle. Furthermore, definitive molecular target assignment requires complementary biochemical or genetic evidence.

In addition to its pharmacological applications, the platform demonstrated sensitivity to type I interferons, supporting its potential utility for examining host-mediated regulation of NiV RNA synthesis. Type I interferons induce a broad antiviral response involving numerous interferon-stimulated genes, several of which can influence viral RNA replication or transcription. The observed reduction in minigenome reporter activity following interferon treatment is therefore consistent with the capacity of host antiviral responses to suppress viral replication-complex activity. However, these experiments do not identify the specific interferon-stimulated effectors responsible for inhibition or distinguish direct effects on viral RNA synthesis from indirect effects on cellular processes required for reporter expression. Further studies incorporating appropriate molecular and cellular controls would be necessary to define the underlying mechanisms. Nevertheless, these findings highlight the broader utility of this platform for investigating host factors that regulate NiV replication-complex activity.

Although the NiV minigenome system is a valuable research tool, it has limitations: (1) it is primarily an *in vitro* tool designed to replicate a reporter RNA and does not fully recapitulate the complexities of viral replication within an infected host; thus, the minigenome system does not study viral entry, assembly, budding, or the full spectrum of interactions occurring during authentic infection. Thus, antivirals identified through minigenome screening require confirmation in infection-based assays conducted under appropriate containment conditions. (2) Plasmid-transfection-based minigenomes have a finite lifespan and must be recreated before each experiment; (3) Assay performance may vary across cell types and experimental formats, and the present results do not establish equivalent sensitivity across all cellular contexts; and (4) Minigenome systems typically do not engage the complete host immune response, limiting understanding of virus-immune-system interactions during natural infection. Results obtained with the system should therefore be interpreted in conjunction with complementary approaches, such as *in vitro* biochemical assays and BSL-4 NiV infection studies.

Despite these limitations, the optimized NiV minigenome platform offers several practical advantages for antiviral research. Its broad signal-to-background range facilitates quantitative assessment of replication-complex activity, while the complementary reporter systems provide an additional means of evaluating the consistency of pharmacological responses. The demonstration of concentration-dependent inhibition by RDV, together with favorable performance in a 96-well format, supports its use for compound identification and the development of screening workflows. Furthermore, its sensitivity to interferon treatment suggests applications beyond small-molecule screening, including investigations of cellular pathways that influence viral RNA synthesis.

In conclusion, we have established a sensitive, quantitatively characterized, dual-reporter NiV minigenome platform suitable for evaluating inhibitors of viral replication-complex activity. By combining improved signal discrimination, complementary reporter measurements, and demonstrated pharmacological responsiveness, this system extends the experimental toolkit available for NiV antiviral discovery. The principal value of this platform lies in providing a practical and adaptable approach for high-throughput screening (HTS) and prioritization of new antiviral candidates, as well as investigating host factors that regulate viral RNA synthesis. However, validation in complementary experimental systems remains essential to establish antiviral efficacy and elucidate the underlying mechanisms of action.

## Materials and Methods

### Cells and viral RNA

Hela cells (Hela CCL-2) and baby hamster kidney (BHK-21) cells (CCL-10) were purchased from ATCC (Manassas, VA, USA). Human hepatocellular carcinoma (Huh-7) cells (JCRB0403) were purchased from JCRB Cell Bank (Japan). Human embryonic kidney (HEK) 293T cells (CRL-11268, ATCC) stably express the SV40 large T antigen, are resistant to neomycin, and were selected for their high transfectability. All cells were all cultured in humidified conditions at 37°C in 5% CO_2_ in Dulbecco’s modified Eagle’s medium (DMEM, #10313-021, Gibco, Waltham, MA, USA) supplemented with 10% fetal bovine serum (FBS, #sh30396.03, Cytiva, Marlborough, MA, USA), 2 mM L-glutamine, non-essential amino acids (NEAA, #11140050, Gibco), and 100 U/ml penicillin and 100 µg/ml streptomycin. Genomic RNA from Nipah Virus (200401066 Bangladesh NR-50800) was obtained from BEI Resources (NIAID, NIH, Manassas, VA, USA).

### Antivirals and inhibitors

Remdesivir (RDV, #30354) and ruxolitinib (#11609) were purchased from Cayman Chemicals (Ann Arbor, MI, USA). Baricitinib was manufactured by BioVision (Waltham, MA, USA) and purchased through VWR (2842, Radnor, PA, USA). IFN-α (#11100) and IFN-β (#11410) were purchased from PBL Assay Science (Piscataway, NJ, USA).

### Construction of the Nipah minigenome

The basic Nipah minigenome, featuring the Pol I promoter, nano luciferase reporter, and unique restriction-enzyme sites for potential modifications, was synthesized by Genscript Inc. (Piscataway, NJ, USA). DNA fragments of the NiV N, P, and L genes were obtained through reverse transcription PCR (RT-PCR) using viral RNA as a template. The RT was performed with the SuperScript® III First-Strand Synthesis System (#18080051, ThermoFisher Scientific, Waltham, MA, USA) and gene-specific primers (SEM976 5’-ggaaccaagacaaacacttttgg-3’, SEM977 5’-gcattacctagtagatcttggtc-3’, SEM978 5’-ggatccaagagatttactctagg-3’, SEM979 5’-gatatgcaactgatttgaaacac-3’, SEM980 5’-gacccaggtccttgattgtgc-3’, SEM981 5’-ggaccagcataaattgtcgg-3’). DNA fragments were synthesized by Integrated DNA Technologies Inc. (Coralville, IA, USA). Modifications to the minigenome, including the replacement of promoters and reporters, were performed with the NEBuilder kit according to the manufacturer’s instructions. The NiV N, L, and P genes were cloned into the pcDNA5-FRT-TO vector (ThermoFisher Scientific, Waltham, MA, USA) to facilitate *in trans* protein expression. P proteins with C or C/V/W deficient mutations were generated by PCR-directed mutagenesis and synthesized fragments.

### Nipah minigenome transfection and readout

Cells at approximately 80% confluency were transfected with the Nipah minigenome and N, L, and P expression plasmids using jetPRIME transfection reagent (Polyplus Transfection, Illkirch-Graffenstaden, France). Plasmid quantities for transfection were determined by measuring absorbance at 260 and 280 nm with a NanoDrop spectrophotometer (ThermoFisher Scientific). NanoLuc assays were conducted at 48 h post-transfection using the Nano-Glo Luciferase Assay System (Promega, Madison, WI, USA). Luciferase signal was measured using a GloMax Navigator Microplate Luminometer (Promega). Dose-response curves were generated using Prism software (Graphpad, San Diego, CA, USA)

### Evaluation of cytotoxicity

Cells were seeded in 96-well plates and incubated overnight. The next day, serially diluted compounds were added to the cells. After 2 days of incubation at 37 °C in a CO2 incubator, the XTT reagent (XTT Cell Proliferation Kit II, Roche) was added, and the cells were incubated for 3 hours at 37 °C. Subsequently, the absorbance of the samples was measured at 475 nm using a microplate reader (BioTek). The cytotoxic concentration (CC_50_) was determined based on the viability of mock-infected cells. Dose-response curves were generated using Prism software (GraphPad, San Diego, CA, USA).

### Calculation of Z’

Cells transfected with the Nipah minigenome were reseeded onto 96-well plates on the second day and treated with DMSO or RDV. At 48 hpt, the NLuc activity in the media was measured for 3 technical replicate samples per condition. The mean (µ) and standard deviation (σ) were calculated for each treatment condition. Z’ was calculated as 1-[3σ DMSO + 3σ RDV]/[µ DMSO - µ RDV]; an excellent assay should have Z’ > 0.5, indicating a wide range between positive and negative controls, combined with small standard deviations. A theoretically perfect assay would have Z’ = 1.

### Statistics

Data were tabulated and graphs plotted using Excel (Microsoft, Redmond, WA, USA) or Prism software (Graphpad, San Diego, CA, USA). Statistical tests were performed in Prism.

## Acknowledgements

This work was supported by Pediatric Research Alliance Junior Faculty grant (Project # 130745) and in part by the NIH grant R01AI167356.

We thank Eleftherios Michailidis for useful discussions.

## Author Contributions

Conceptualization: SGS, SL

Methodology: SL, YTO, SGS

Resources: FA, RFS, SGS

Investigation: SL, HZ, KX, CM, NHA, USS

Formal analysis: SL, HZ, SGS

Visualization: SL, NHK

Funding acquisition: SGS, SL

Supervision: SGS, SL

Writing – original draft: SL

Writing – review & editing: SGS, SL, RFS, USS

